# Urbanisation stabilises *Aedes aegypti* density and increases human blood-feeding, raising arbovirus transmission risk in coastal Kenya

**DOI:** 10.64898/2026.12.10.772885

**Authors:** Dickens O. Ochieng, Immaculate N. Kaikitha, Grant L. Hughes, Eva Heinz, Baldwyn Torto, Sheila B. Agha

## Abstract

**Background:** Urbanisation and changing rainfall patterns influence *Aedes* community structure and arbovirus transmission dynamics, but the underlying ecological processes are poorly understood. We investigated how urbanisation and rainfall affect adult *Aedes* density, blood-feeding patterns, and community structure in arbovirus-endemic coastal Kenya over two contrasting rainy seasons.

**Methods:** CO₂-baited BG-traps were deployed at urban, peri-urban and rural sites to sample host-seeking mosquitoes during the 2023 and 2024 long rainy seasons. Species identity was confirmed by cytochrome c oxidase subunit I (*cox1*) barcoding, and generalised linear models were used to evaluate overall *Aedes* diversity and interannual variation in individual-species abundance. The 12S rRNA gene was amplified from engorged females to determine host bloodmeal source. Human versus non-human feeding was compared over urban/peri-urban and rural sites. Additionally, mosquito pools were screened for dengue and chikungunya viruses.

**Results:** *Aedes aegypti* dominated all sites, accounting for 96-99% of all collections, with significantly higher densities in urban areas. *cox1* barcoding confirmed four peri-domestic and sylvatic vectors: *Ae. vittatus*, *Ae. simpsoni* s.l. and *Ae. metallicus* across all sites, and *Ae. chaussieri* exclusively at the rural site. Two *cox1* lineages of *Ae. simpsoni* s.l. were identified, and the first *cox1* sequences for *Ae. chaussieri* were generated. Urban and peri-urban *Ae. aegypti* populations remained stable over time, whereas rural populations declined sharply in 2024, which was a drier year. *Aedes aegypti* human blood-feeding rates ranged from 40% in rural Rabai to 87% in urban Tononoka. Among the peri-domestic and sylvatic vectors, only *Ae. simpsoni* s.l. populations remained stable, and none were blood-fed. All 200 *Ae. aegypti* pools tested negative for both viruses.

**Conclusions:** The existence of multiple *Aedes* species in the region makes it susceptible to diverse arboviruses. The dominance, strong anthropophagy and relatively stable urban density of *Ae. aegypti* confirm its role as the primary arbovirus vector. We recommend incorporating molecular characterisation into routine *Aedes* surveillance to improve vector identification and also adopting novel control tools to reduce vector populations.

## Background

*Aedes aegypti* is a native African mosquito that has adapted to breeding in artificial household water storage containers, facilitating its domestication and evolutionary preference for human blood [1–4]. It is the primary urban vector for major viruses such as dengue, chikungunya, yellow fever, and Zika [3,5]. *Aedes aegypti* currently has a global distribution, though established populations are mainly found in the tropics and subtropics [6]. In the last decade, *Ae. albopictus*, an invasive and competent arbovirus vector, has invaded urban and peri-urban parts of Africa, raising concerns about changing arbovirus transmission patterns [7–10]. Although reports of *Ae. albopictus* on the East African mainland are limited [11,12], extensive surveys have implicated peri-domestic and sylvatic vectors like *Ae. simpsoni* s.l., *Ae. vittatus*, *Ae. metallicus*, *Ae. africanus*, and *Ae. keniensis* in major arbovirus outbreaks in rural and sylvatic settings [12–17].

Historically, in Africa, arbovirus transmission was primarily documented in forest settings [18], where it is maintained among non-human primates by sylvatic vectors such as *Ae. africanus*. Occasionally, spillover transmission occurs in rural environments and is maintained by a peri-domestic vector such as *Ae. bromeliae*, a member of the *Ae. simpsoni* complex [12,14,16]. These vectors preferentially breed in natural container habitats such as tree holes, rock pools and plant axils [16], with populations closely mirroring rainfall patterns. On the other hand, across the African region, *Ae. aegypti* breeds in artificial containers that persist year-round, so densities may remain high even when rainfall is low, driving the urban arbovirus transmission cycle [7,12,14,16,19–27].

Urbanisation is growing at an unprecedented rate across Africa. As humans encroach on pristine landscapes, these peri-domestic and sylvatic vectors lose their natural breeding habitats and how they re-adapt to changing environments would define their potential role in urban arbovirus transmission [3]. Mosquito surveillance across urban Africa is increasingly reporting the presence of some of these peri-domestic and sylvatic vectors, especially *Ae. simpsoni* s.l., *Ae. vittatus, and Ae. metallicus* [21,22,27,29–31]. However, it remains unclear whether these vectors are transient urban visitors or have established populations that can alter arbovirus transmission risk in invaded areas. Artificial water-holding containers may also support the immature stages of these vectors, potentially allowing urban populations to establish. We therefore asked whether, when present, these species maintain stable adult populations across years.

Rapid unplanned urbanisation also affects the composition and availability of vertebrate hosts, which in turn alters the host-seeking behaviour and blood-feeding patterns of urban and rural vector populations [24,32–34]. Rural and sylvatic ecosystems support greater host diversity, allowing vector populations to adopt opportunistic, generalist feeding habits [19]. In densely populated urban environments, humans are the most accessible blood source, leading to frequent vector-human contact and a significant shift toward anthropophagy, as is the case for *Ae. aegypti* [19]. Although peri-domestic and sylvatic vectors have been reported in urban ecologies [7], our understanding of their host blood-feeding patterns remains limited. A stable urban population, a preference for human blood meals, and susceptibility to epidemic strains of arboviruses are important factors that would determine the vector potential of these vectors and define their role in the changing arbovirus transmission patterns. Beyond host availability, host-feeding choices are influenced by an intrinsic factor such as vector genetics [2,19]. Whether vector genetics or host availability prevails in shaping host preference in urban areas remains a major knowledge gap for these vectors.

In coastal Kenya, a diverse *Aedes* community exists, and recurrent dengue and chikungunya outbreaks in the region [23,35,36] make it important to characterise how changing environments and fluctuating rainfall patterns influence shifts in ecological traits. Here, urban, peri-urban, and rural communities are in proximity, sometimes with poorly defined boundaries. Previous studies in this endemic region have primarily focused on *Ae. aegypti* alone, documenting its distribution in urban or rural areas and characterising its breeding and blood-feeding habitats [20,21,23,25,26,32–34]. With the increasing reports of the presence of peri-domestic and sylvatic vectors in endemic areas, there is a need to expand *Aedes* mosquito surveillance beyond *Ae. aegypti*. This study characterised and compared adult *Aedes* mosquito traits across an urban, peri-urban and rural interface in coastal Kenya to understand how urbanisation and rainfall affect arbovirus risk. We compared adult density, blood-feeding patterns, and community structure across two consecutive long rainy seasons with contrasting rainfall intensities, and screened field-collected mosquitoes for dengue and chikungunya viruses.

## Methods

### Study area

This study was carried out in two arbovirus-endemic counties, Mombasa and Kilifi, in the coastal region of Kenya, across four sites representing urban, peri-urban, and rural environments. The urban setting was represented by Ganjoni and Tononoka, two densely populated neighbourhoods in Mvita subcounty on Mombasa Island, characterised by extensive built infrastructure, limited vegetation, and proximity to the central business district (Fig. 1). Changamwe, located on the mainland immediately west of Mombasa Island, represented the peri-urban setting, with a mixture of unplanned industrial growth and transitional residential zones and higher vegetation cover than the urban sites (Fig 1). Rabai, located approximately 25 km northwest of Mombasa in Kilifi County, represented the rural setting, with dispersed homesteads surrounded by farmland, shrubs, fruit trees, and patches of natural vegetation (Fig 1).

**Figure 1.**
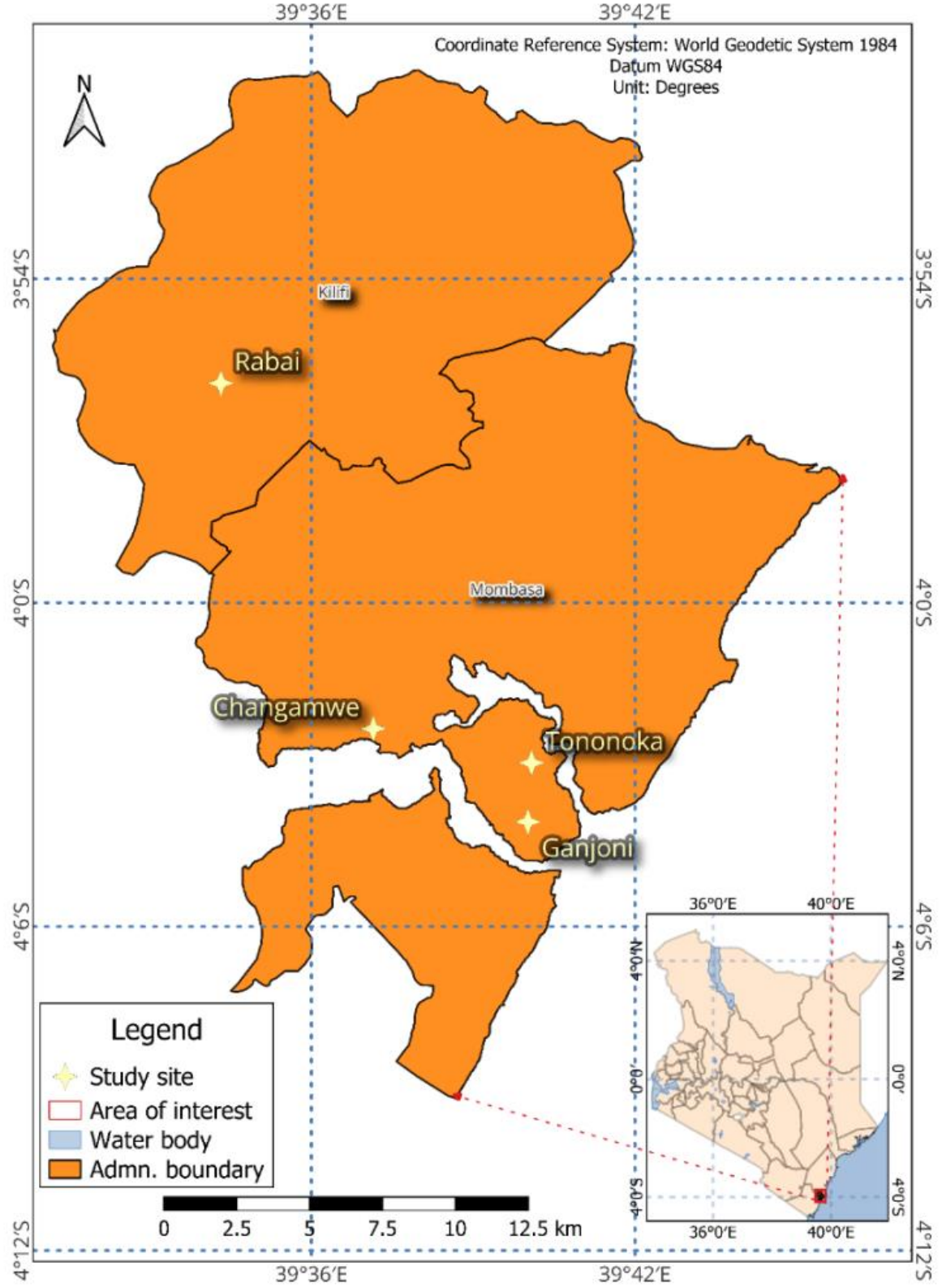
Location of study sites in coastal Kenya. Map showing the four sampling locations: Ganjoni and Tononoka (urban, Mombasa Island), Changamwe (peri-urban, Mombasa mainland), and Rabai (rural, Kilifi). Insets show their relative positions within the coastal region of Kenya.

The coastal region has a tropical climate with two rainy seasons. The long rains occur between April and June, and the short rains between October and December. Mosquito sampling was conducted during the long rainy seasons between May and June in 2023 and 2024, when mosquito abundance and species diversity are typically highest [21]. Weather data for each study site were obtained from the NASA POWER database (https://power.larc.nasa.gov/data-access-viewer/). Daily weather conditions at each site were summarised for the sampling days and for the 14 days preceding sampling. The variables considered were mean daily temperature, relative humidity, and rainfall, and diurnal temperature range was calculated as the difference between daily maximum and minimum temperatures. Mean values for each variable were estimated separately for every site and sampling period (Table S1).

### Adult mosquito survey, identification and community structure

#### Mosquito collection

Adult mosquitoes were sampled using BG-traps baited with carbon dioxide. Traps were placed outdoors, close to shade and vegetation, within the household compound, and were allowed to run for 12 h, from 6:30 am to 6:30 pm the same day. Carbon dioxide was supplied to the traps as dry ice (∼0.5 kg) placed in a 2L insulated container (igloo). A total of 12 traps were deployed in each study area and mosquito trapping was conducted for 2-6 days consecutively per site. Adult mosquitoes collected in the traps were transported to the field-site laboratory, where they were knocked down using triethylamine. Mosquitoes were immediately placed in liquid nitrogen, transported to the Martin Luscher Emerging Infectious Disease Laboratory at *icipe*, Nairobi, and stored at –80 °C until identification and further analysis.

#### Morphological identification and community structure

Adult mosquitoes were morphologically identified to species level using taxonomic keys [37–39], and count data per species and study site were captured in Excel. Females were additionally grouped according to their blood-feeding status and unfed females were pooled (1-25 mosquitoes per pool) according to species for virus screening. Adult mosquito density was estimated as the mean number of female mosquitoes collected per trap per day. Because peri-domestic and sylvatic *Aedes* species were rarely collected in BG-traps, density estimates were limited to *Ae. aegypti* and were calculated separately for each study site and sampling year. Species richness was defined as the total number of *Aedes* species recorded at each site. Species diversity was estimated using the Shannon Diversity Index (H), while species evenness was calculated using Pielou’s evenness index (J), derived by dividing Shannon diversity by the natural logarithm of species richness. Species evenness was used to assess how uniformly individuals were distributed among the different *Aedes* species at each site and sampling year.

#### Molecular identification

We used molecular techniques to confirm the identity of randomly selected mosquitoes from the peri-domestic and sylvatic vectors collected. Genomic DNA was extracted from whole mosquitoes using ISOLATE II Genomic DNA Kit (Bioline, London, UK) according to the manufacturer’s instructions. DNA quantity was assessed using a NanoDrop spectrophotometer (Thermo Scientific, Massachusetts, USA) and mitochondrial cytochrome *c* oxidase subunit I (*cox1*) gene was amplified using primer pairs LCO1490 (5’-GGTCAACAAATCATAAAGATATTGG-3’) and HCO2198 (5’-TAAACTTCAGGGTGACCAAAAAATCA-3’) targeting the ∼710bp region [40]. Amplification used MyTaq DNA polymerase (Bioline, UK) on a Mastercycler nexus (Eppendorf, Germany). The cycling conditions were an initial denaturation at 95°C for 2 min, followed by 40 cycles of denaturation at 95°C for 30 s, annealing at 45°C for 60 s, and extension at 72°C for 30 s, with final extension at 72°C for 7 min. PCR products were cleaned using ExoSAP-IT (Affymetrix, Santa Clara, CA, USA) according to the manufacturer’s instruction and sanger sequencing of the forward strand was outsourced from a commercial sequencing service provider (Macrogen Inc., The Netherlands).

Sequences were viewed and edited in Chromas embedded in MEGA 12 [41], quality-screened, and trimmed before analysis. Sequences retained for analysis ranged from 366 to 630 bp (mean 556 bp). The final dataset comprised 35 sequences from this study and nine GenBank reference sequences, three each for *Aedes simpsoni* (LC670022, OP714119, KT881398), *Ae. metallicus* (KU380347, LC670033, LC662765) and *Ae. vittatus* (LC670005, MN552298, KU380451). No reference sequence was available for the vectors morphologically identified as *Ae. chaussieri* [37]. *Culex quinquefasciatus* (MK370091) was used as the outgroup.

Sequences were aligned with MUSCLE in MEGA 12 [41]. A maximum likelihood tree was inferred under the Tamura 3-parameter model with gamma-distributed rates and invariant sites (T92+G+I), selected as the best-fitting model, using 573 positions after pairwise deletion of gaps and missing data. Node support was estimated from 1,000 bootstrap replicates, and the tree was visualised in FigTree v1.4.4. Mean uncorrected *p*-distances within and between groups were calculated in MEGA 12 using pairwise deletion, with standard errors estimated from 1,000 bootstrap replicates. The sequences generated in this study were deposited in GenBank under accession numbers QB480916–QB480950.

### Mosquito blood meal analysis

We further analysed female mosquitoes previously classified as freshly blood-fed by PCR to determine their blood meal source. To achieve this, a sterile scalpel was used to separate the mosquito abdomen from the thorax, and DNA was extracted from the abdomen of individual females using the ISOLATE II Genomic DNA Kit (Bioline, Germany) as per the manufacturer’s recommendation. The 500 bp region of the mitochondrial 12S rRNA gene, a target widely used for vertebrate blood meal identification, was targeted using the primer pair 12S3F (5’-GGGATTAGATACCCCACTATGC-3’) and 12S5R (5’-TGCTTACCATGTTACGACTT-3’) [32,42]. Amplification used MyTaq DNA polymerase (Bioline, Germany), with an annealing temperature of 59°C. PCR products were purified using ExoSAP-IT, and unidirectional (forward-strand) sequencing was outsourced to a commercial company (Macrogen Inc., The Netherlands). Blood-meal hosts were identified by comparing the 12S sequences against the GenBank database using BLAST, and each host was assigned based on the best match (≥98% identity). Human Blood Index (HBI) was calculated as the proportion of identified blood meals that contained human blood.

### Arbovirus screening

Mosquito pools were screened for viral RNA by RT-PCR and for infectious virus by cell culture. ***RT-PCR:*** Mosquito pools were homogenized using a Tissuelyser II (Qiagen, Germany) and total RNA was extracted from mosquito homogenates using TRIzol reagent according to optimized laboratory protocol. RNA was reverse transcribed to cDNA using the cDNA synthesis kit (Solis BioDyne, Estonia) with oligo (dT) and primers in a Mastercycler nexus (Eppendorf, Germany) with cycling conditions set at 25°C for 10 mins, 50°C for 15 mins and 85°C for 5 mins. The cDNA was screened for *Flavivirus* and *Alphavirus* RNA by conventional PCR using MyTaq DNA polymerase (Bioline, UK). Flaviviruses were targeted with FU1 (5’-TACAACATGATGGGAAAGAGAGAGAA-3’) and cFD2 (5’-GTGTCCCAGCCGGCGGTGTCATCAGC-3’) [43], with an initial denaturation of 95°C for 3 mins followed by 35 cycles at 95°C for 30 s, 55°C for 30 s and 72°C for 30 s and a final extension of 72°C for 7 min. Alphaviruses were targeted with primers VIR2052F (5’-TGGCGCTATGATGAAATCTGGAATGTT-3’) and VIR2052R (5’-TACGATGTTGTCGTCGCCGATGAA-3’) [44], under the same cycling conditions but with annealing at 49°C. Dengue and chikungunya virus RNA, reverse-transcribed alongside the samples, served as positive controls in every run.

#### Cell culture assay

Concurrently with the PCR assays, freshly grown Vero cells (E6) were seeded in 48-well plates in growth media (Minimum Essential Medium (MEM) with 10% Fetal Bovine Serum (FBS), 2% L-glutamine, 2% antibiotics/antimycotics) and after 24 hours, 25 µL of the mosquito homogenate (one pool per well) was inoculated onto a confluent cell monolayer. The inoculated plates were incubated at 37°C for one hour with 15 minutes of gentle rocking to allow virus adsorption into the monolayer. 1 mL of maintenance medium was then added (Minimum Essential Medium with 2% FBS, 2% L-glutamine, 2% antibiotics/antimycotics). Cells were then incubated at 37°C and observed daily for up to 14 days under an inverted microscope to determine cytopathic effect (CPE). Media containing cells were harvested from wells showing signs of CPE and further assayed by RT-PCR to detect the viruses of interest (dengue and chikungunya). Briefly, viral RNA was extracted from the harvested cells using Trizol-LS reagent and reverse transcribed as described above. Samples were first screened using *Flavivirus* and *Alphavirus* primers and then confirmed using consensus dengue– and chikungunya-virus-specific primers. The D1 and D2 consensus primers targeted a 511bp region of the dengue virus (D1 5’-TCAATATGCTGAAACGCGCGAGAAACCG-3’, D2: 5’ TTGCACCAACAGTCAATGTCTTCAGGTTC 3’) [45], and cycling conditions were an initial denaturation at 95°C for 3 min, followed by 35 cycles of 95°C for 30 s, 57°C for 30 s, and 72°C for 30 s, and a final extension at 72°C for 7 min. For the chikungunya virus specific primers 7028-F (5’-TGCGCGGCCTTCATCGGCGACTAC-3’) and 8288-R (5’-CCAGGTCACCACCGAGAGGG-3’), the cycling conditions were 95°C for 3 mins followed by 35 cycles at 95°C for 30 s, 57°C for 30 s and 72°C for 30 s and final extension of 72°C for 7 min [46].

### Data Analysis

Mosquito count data were highly overdispersed and included many zero values, particularly for the peri-domestic and sylvatic *Aedes* species. Adult abundance was therefore analysed using generalised linear models (GLMs) with a negative binomial error distribution and a log-link function. For *Ae. aegypti*, abundance was modelled as a function of study site, sampling year, and their interaction to determine whether temporal changes differed across sites. Changamwe and the 2023 long rainy season were used as the reference categories. Because numbers of *Ae. vittatus*, *Ae. simpsoni* s.l., and *Ae. metallicus* were low, separate negative binomial models were fitted for each species using sampling year as the only explanatory variable to assess interannual changes in abundance. Model coefficients are presented as estimated log effects, and significance was assessed using Wald z-tests. The sex ratio of adult *Ae. aegypti* collected in BG-traps was compared using a Chi-square test. Human blood-feeding was analysed only for *Ae. aegypti,* as no blood-fed peri-domestic or sylvatic species were collected. Blood meals were grouped as either human or non-human, and the combined urban and peri-urban sites were compared with the rural site using Fisher’s exact test. Species richness, Shannon diversity (H), and Pielou’s evenness (J) were used to compare adult community structure across the study sites. All analyses were performed in R version 4.3.0 at α = 0.05 level of significance. Negative binomial models were fitted using the MASS package, diversity analyses were conducted using vegan, and figures were prepared in ggplot2 and GraphPad Prism version 11.0.0.

## Results

### Adult *Aedes aegypti* density varies across the urban, peri-urban and rural sites and between years

Of a total of 13,214 mosquitoes captured from 320 BG-traps, 9,771 (74%) were identified as *Ae. aegypti*. Significantly more females (61.1%; n = 5,969) than males (38.9%; n =3,802) were collected (χ² = 480.59, df = 1, *p* < 0.001). Weather conditions were generally similar across sites during the 2023 sampling period, with mean temperatures close to 24 °C and relative humidity above 85% (Table S1). In 2024, rainfall was lower at all sites during the sampling period. This was particularly noticeable at the rural site of Rabai, where mean daily rainfall reduced from 4.8 mm day⁻¹ in 2023 to 0.2 mm day⁻¹ in 2024, accompanied by lower relative humidity and greater daily temperature fluctuations (Fig. 2A, B and C; Table S1).

**Figure 2.**
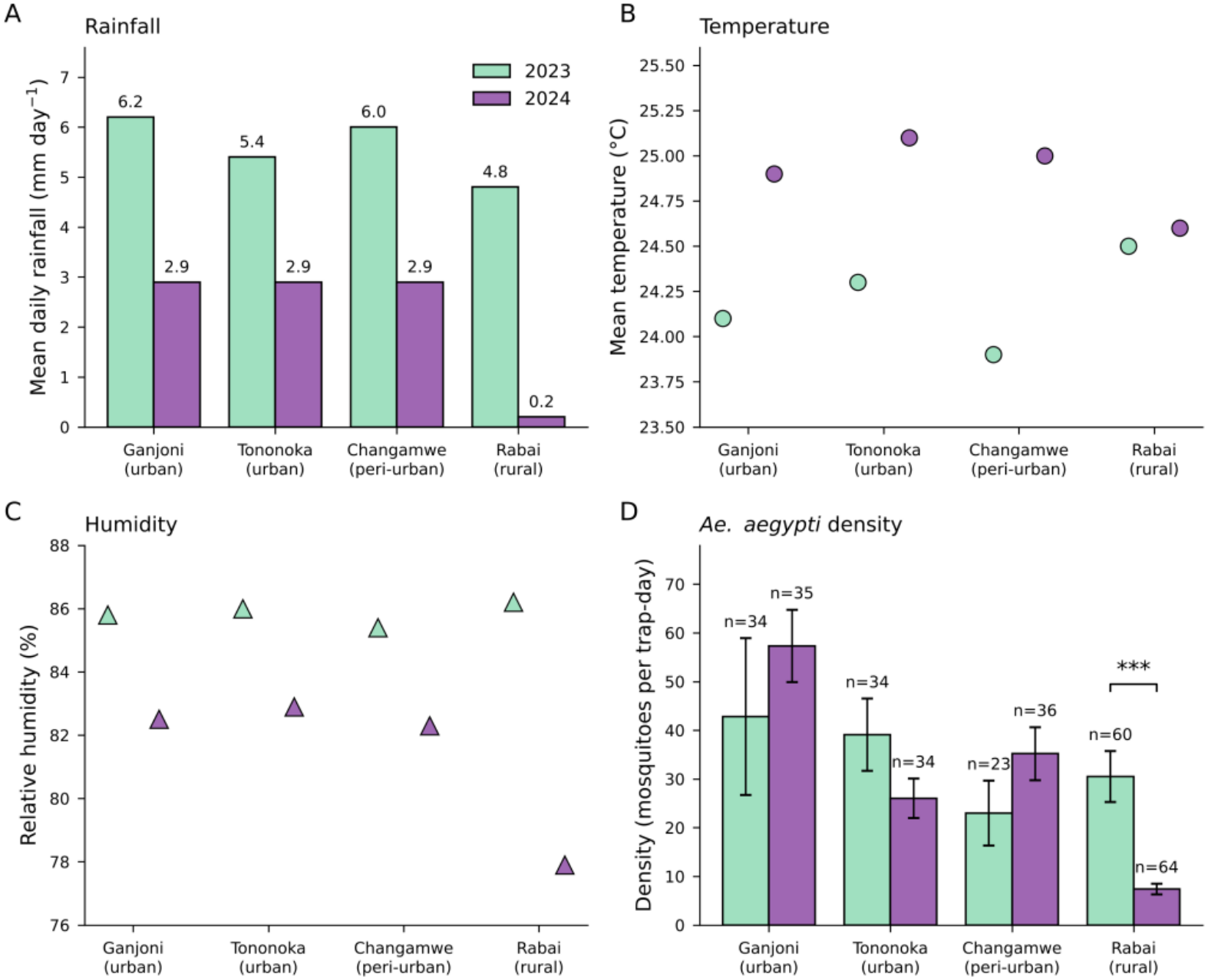
Weather conditions and *Aedes aegypti* density across the urban, peri-urban and rural sites in 2023 and 2024. (A) Mean daily rainfall, (B) mean temperature and (C) mean relative humidity per site (NASA POWER; Table S1). (D) *Ae. aegypti* density (mean catch per BG-trap per day); bars are means, error bars ± 1 SEM, *n* = trap-days per site-year. *** indicates the only significant within-site between years (Rabai; negative-binomial GLM, *p* < 0.0001). Sites ordered urban (Ganjoni, Tononoka), peri-urban (Changamwe), rural (Rabai).

The 9,771 *Ae. aegypti* collected were distributed across the sites as follows: Ganjoni (35.4%; n = 3,461), Tononoka (22.6%; n = 2,213), Changamwe (18.4%; n = 1,795), and Rabai (23.6%; n = 2,302). When sampling effort was accounted for, significantly higher numbers of *Ae. aegypti* were recorded at the two urban sites, Ganjoni (estimate = 0.621 ± 0.27, z = 2.31, *p* = 0.021) and Tononoka (estimate = 0.531 ± 0.27, z = 1.97, *p* = 0.049), compared with Changamwe (the peri-urban reference site). Adult density in Rabai was not significantly different from that observed in Changamwe (estimate = 0.282 ± 0.24, z = 1.15, *p* = 0.249).

Adult density patterns differed among sites between 2023 and 2024. In Changamwe, the absolute number of adults collected was higher in 2024 than in 2023 (n = 1,266 vs 529), although this difference was not significant after accounting for sampling effort (estimate = 0.425 ± 0.27, z = 1.61, *p* = 0.110). A similar pattern was observed in Ganjoni, where adult density also increased between 2023 and 2024 although this was not statistically significant (n = 1,455 vs 2,006; estimate = 0.292 ± 0.24, z = 1.23, *p* = 0.219). In contrast, fewer *Ae. aegypti* were collected in Tononoka in 2024 compared to 2023 though this decline was also not statistically significant (n = 1,328 vs, 885; estimate = –0.406 ± 0.24, z = –1.68, *p* = 0.092). Rabai, the rural site, showed the greatest decline and was the only site where *Ae. aegypti* density differed significantly between years (n = 1,830 in 2023 vs 472 in 2024; estimate = –1.420 ± 0.18, z = –7.76, p < 0.0001).

When adult *Ae. aegypti* density (mosquitoes per trap-day) was estimated to account for differences in sampling effort across sites, the patterns were consistent with those described above (Fig. 2D). In the 2023 survey, adult densities were highest at the urban sites (Ganjoni = 42.8 and Tononoka = 39.1 mosquitoes per trap-day), followed by the rural site (Rabai = 30.5), and lowest at the peri-urban site (Changamwe = 23.0). In 2024, density increased at the urban site of Ganjoni (57.3) and the peri-urban site of Changamwe (35.2), while it decreased at the urban site of Tononoka (26.0) and at the rural site of Rabai, where it fell to 7.4 (Fig. 2D).

### *Aedes aegypti* host feeding shifts from animals toward humans with urbanisation

Blood meal data were obtained from 115 *Ae. aegypti* mosquitoes collected from the different sites (Ganjoni n = 27; Tononoka n = 52; Changamwe n = 21; and Rabai n = 15), and variations in host blood-feeding patterns were observed across sites (Fig. 3). *Aedes aegypti* demonstrated a high anthropophilic behaviour in the urban (Ganjoni = 74%; Tononoka = 87%) and peri-urban sites (Changamwe = 76%), where most of its blood meals were obtained from human hosts. A very small proportion of the blood meals in these sites was obtained from domestic animals like cats, dogs, and goats. Rodents were additionally identified as an alternative source of blood for *Ae. aegypti* in the peri-urban site (Fig. 3). In Rabai, the human blood-feeding rate of *Ae. aegypti* decreased to 40%. At this site, in addition to humans, *Ae. aegypti* (60%) fed more frequently on peri-domestic animals, including lizards, dogs, cats, and rodents (Fig. 3).

**Figure 3.**
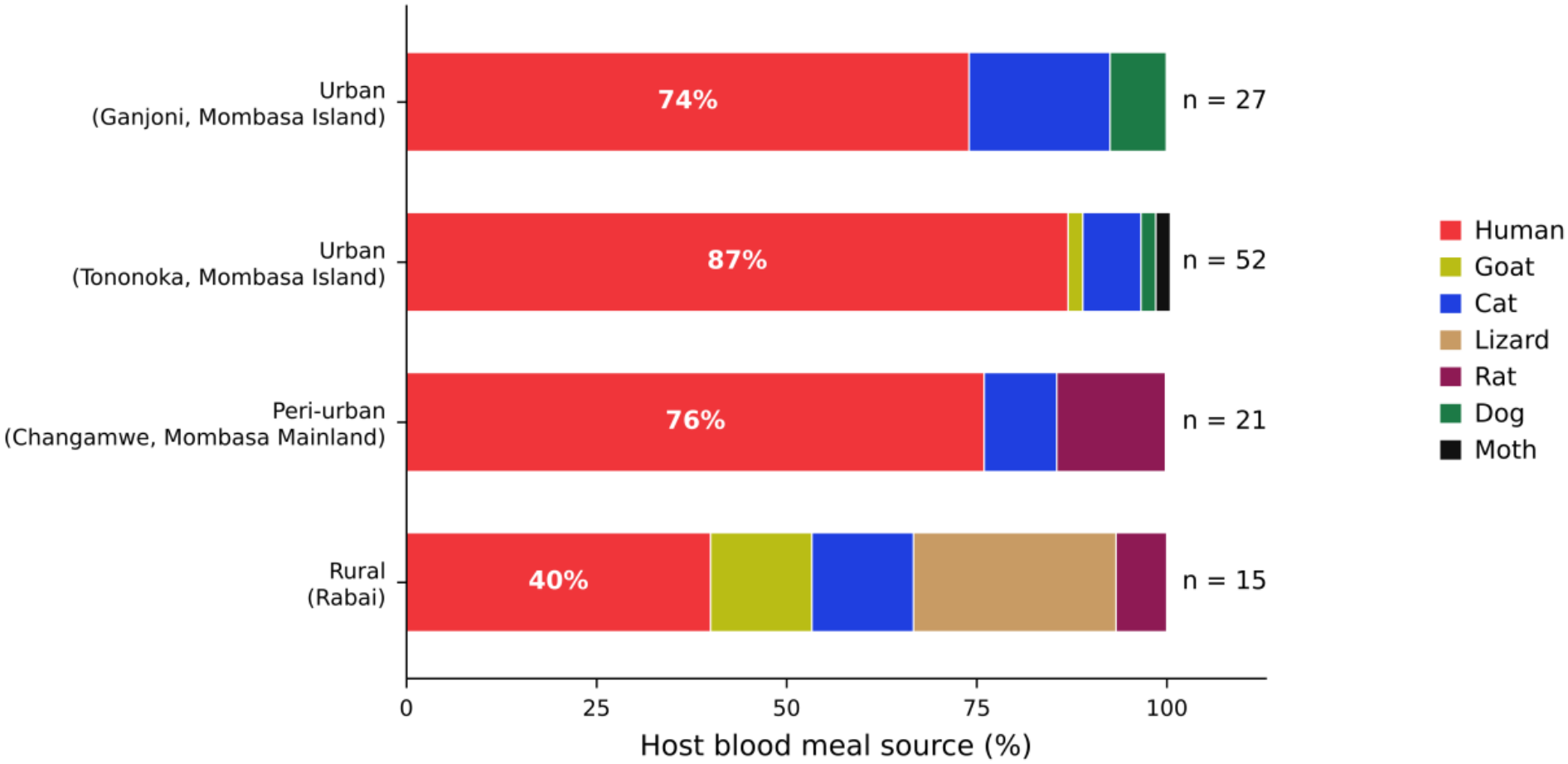
Host blood-meal sources of *Aedes aegypti* across the urban, peri-urban and rural sites. Stacked bars show the percentage of identified blood meals from each vertebrate host at each site. The human percentage is shown on each bar, and *n* is the number of blood-fed *Ae. aegypti* analysed per site; no mixed-host blood meals were detected. Sites are ordered urban (Ganjoni, Tononoka), peri-urban (Changamwe) and rural (Rabai).

When the urban and peri-urban sites were combined, *Ae. aegypti* fed significantly more often on humans than in the rural site, Rabai (Fisher’s exact test, *p* = 0.0017). The human blood index was 0.74, 0.87, 0.76, and 0.40 in Ganjoni, Tononoka, Changamwe, and Rabai, respectively, with the odds of a human blood meal being approximately six times higher in the urban and peri-urban sites (odds ratio = 6.26, 95% CI: 1.75-24.22).

### Adult *Aedes* community composition varies across the urban, peri-urban and rural sites

In addition to *Ae. aegypti*, peri-domestic and sylvatic *Aedes* species were collected in BG traps across all sites, though in much lower numbers (Table 1). *Aedes vittatus* (n = 103) was more frequent in urban sites (Ganjoni and Tononoka: 87% of collections) than in peri-urban or rural areas, with higher abundance in 2024 than 2023 (*p* = 0.02). *Aedes simpsoni s.l* (n = 206) showed a different distribution, occurring at high frequency in urban Ganjoni and Tononoka (70% of collections) and rural Rabai (28%), but rare in Changamwe (2%). Abundance remained stable between years (*p* = 0.31). *Aedes metallicus* (n = 32) was predominantly rural, with 84% of individuals collected in Rabai and only a few collected outside this site. Overall, *Ae. metallicus* abundance declined significantly in 2024 (*p* < 0.001). *Aedes chaussieri* was collected in low numbers (n = 7), and its presence was limited to Rabai, the rural site.

**Table 1.** Distribution of peri-domestic and sylvatic *Aedes* species collected in BG traps across study sites.

| **Species** | **Ganjoni (urban)** | **Tononoka (urban)** | **Changamwe (peri-urban)** | **Rabai (rural)** | **Total** | **Interannual pattern** |
|---|---|---|---|---|---|---|
| *Aedes vittatus* | 59 | 31 | 9 | 4 | 103 | Increase*<br>(n = 26, 2023 vs n = 77, 2024) |
| *Aedes simpsoni s.l* | 83 | 62 | 3 | 58 | 206 | Stable<br>(n = 114, 2023 vs n = 92, 2024) |
| *Aedes metallicus* | 1 | 3 | 1 | 27 | 32 | Decrease**<br>(n = 31, 2023 vs n = 1, 2024) |
| *Aedes chaussieri* | 0 | 0 | 0 | 7 | 7 | Decrease<br>(n = 6, 2023 vs n = 1, 2024) |

\**p* = 0.021; \*\**p* < 0.001 (negative-binomial GLM, year effect; Wald test)

Despite the presence of multiple *Aedes* species at each site, *Ae. aegypti* dominated the adult community accounting for 96-99% of all collections (Fig. 4A, B). Overall species richness was five, comprising *Ae. aegypti*, *Ae. vittatus*, *Ae. simpsoni* s.l., *Ae. metallicus* and *Ae. chaussieri*. Richness was four at each of the urban and peri-urban sites and reached five only at rural Rabai, where *Ae. chaussieri* was uniquely recorded. Shannon diversity differed among sites (*p* = 0.004), with lowest diversity at the peri-urban site Changamwe (H = 0.04-0.05) and higher diversity at the rural and urban sites (H = 0.14-0.23; Fig. 4C). Diversity did not differ significantly between years (*p* = 0.969). Species evenness was low across all sites (Pielou’s evenness range: 0.03-0.21), indicating that despite the presence of peri-domestic and sylvatic species, *Ae. aegypti* dominated at each location.

**Figure 4.**
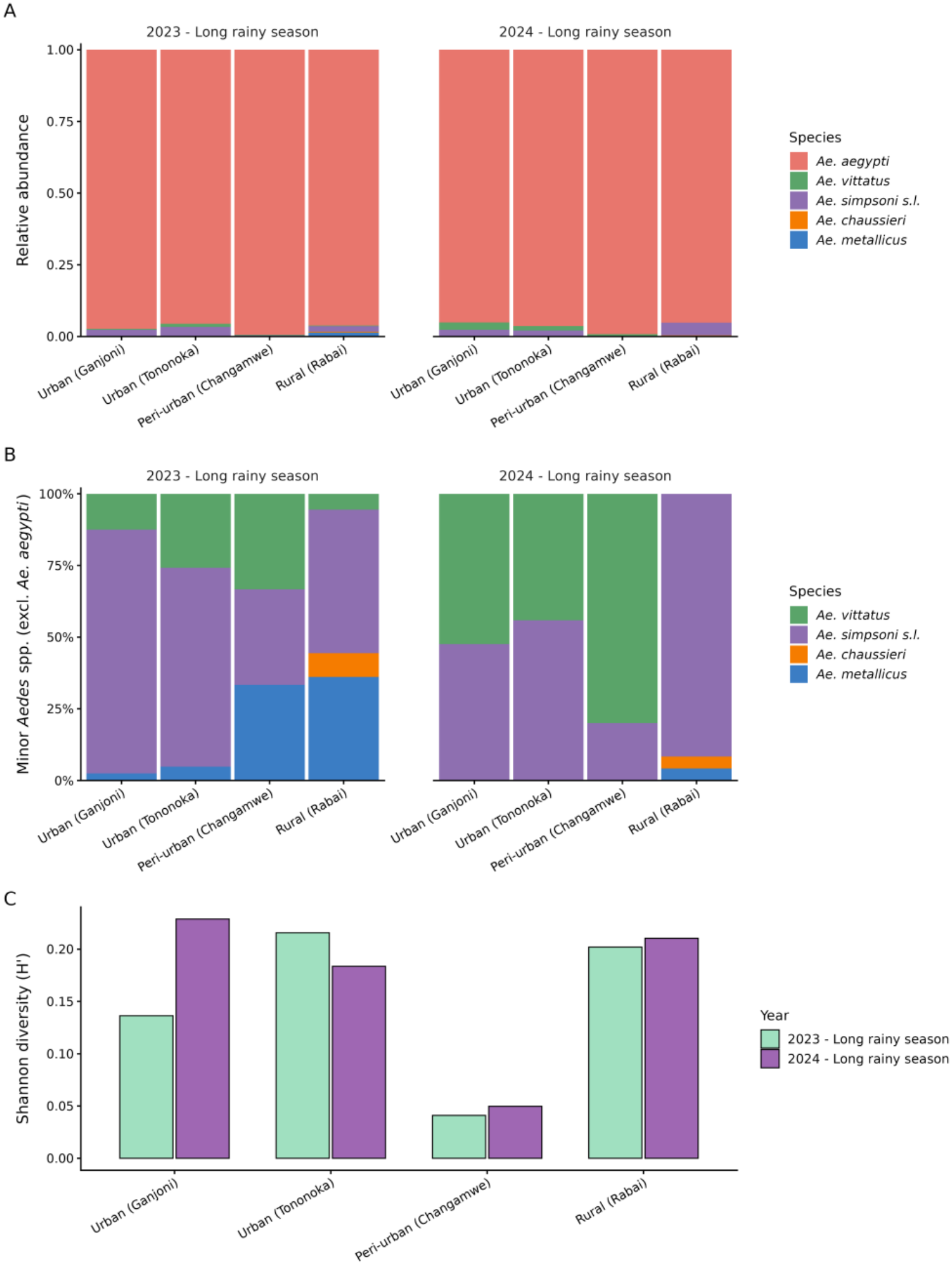
Adult *Aedes* community composition across the urban, peri-urban and rural sites in 2023 and 2024. (A) Relative abundance of adult *Aedes* species collected at the urban (Ganjoni and Tononoka), peri-urban (Changamwe) and rural (Rabai) sites. (B) Relative abundance of the minor *Aedes* spp. (*Ae. aegypti* excluded and the remaining four species rescaled to 100%), shown to make the less abundant taxa visible. (C) Shannon diversity index (H) of the adult *Aedes* community by site and sampling year; diversity differed significantly among sites (*p* = 0.004), with the lowest diversity at the peri-urban site Changamwe (H = 0.04-0.05) and higher diversity at the rural and urban sites (H = 0.14-0.23). Values were calculated from all adult *Aedes* identified morphologically at each site and year.

### Molecular Phylogeny and genetic divergence of the peri-domestic and sylvatic vectors

*cox1* sequences were obtained from 35 adult mosquitoes: 12 *Ae. metallicus*, 12 *Ae. simpsoni s.l*, 6 *Ae. vittatus* and 5 *Ae. chaussieri*. All four morphologically identified peri-domestic and sylvatic *Aedes* species formed monophyletic clades with strong bootstrap support (97-99%) (Fig. 5). *Aedes vittatus* was sister to the other three species (89%). *Aedes chaussieri* grouped with *Ae. metallicus*, but with weak support (58%), and the relationships among *Ae. chaussieri*, *Ae. metallicus* and *Ae. simpsoni* were not resolved. Genetic divergence between and within groups (species) is reported as mean uncorrected p-distances over the aligned *cox1* region (573 positions; Table 2). Because no fixed *cox1* threshold defines *Aedes* species, we based species identities on the phylogeny, tree topology, and bootstrap support, with the p-distances reported as supporting evidence. Within-group distances were low for every species (0.5-0.9%; Table 2).

**Figure 5.**
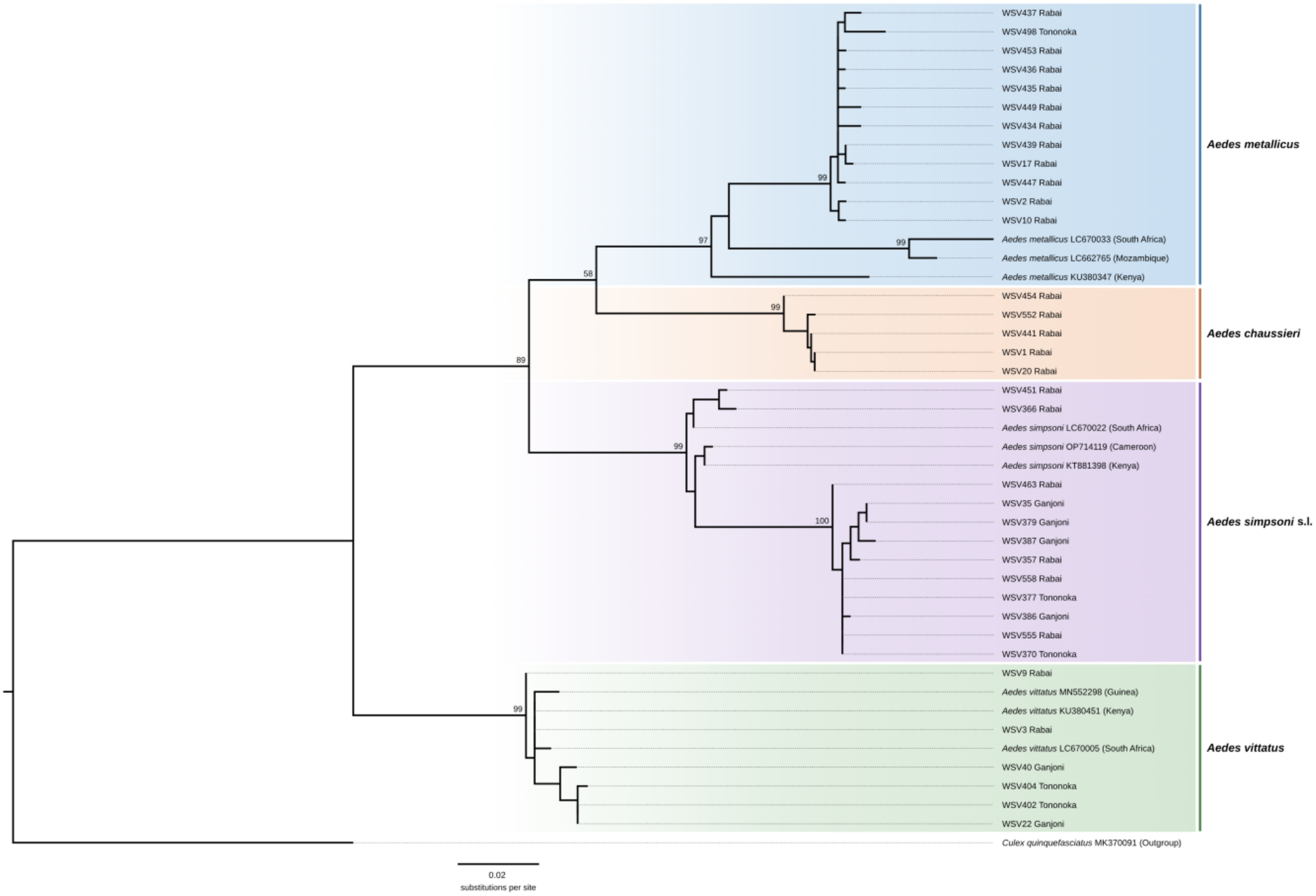
Maximum likelihood phylogeny of *cox1* sequences from adult *Aedes* collected with BG-traps in coastal Kenya. The tree was inferred in MEGA 12 under the Tamura 3-parameter model with gamma-distributed rates and invariant sites (T92+G+I) from 573 positions, and rooted with *Culex quinquefasciatus* (MK370091). Bootstrap support values (1,000 replicates) are shown for the main nodes. Sequences from this study are labelled by sample code and collection site (Rabai, Kilifi County; Tononoka and Ganjoni, Mombasa County); GenBank reference sequences are labelled by species, accession number and country of origin. Shaded panels indicate morphological species identification. No reference sequence was available for *Ae. chaussieri*. Scale bar, substitutions per site.

**Table 2.** Mean uncorrected *cox1* p-distances (%) within and between groups of adult *Aedes* sequences and GenBank reference sequences.

| **Species-Group** | **1** | **2** | **3** | **4** | **5** | **6** | **7** | **8** |
|---|---|---|---|---|---|---|---|---|
| 1. *Ae. metallicus* (this study, n = 12) | **0.8 (0.2)** |  |  |  |  |  |  |  |
| **2.** *Ae. metallicus* (GenBank, n = 3) | 6.6 (0.9) | **5.7 (0.8)** |  |  |  |  |  |  |
| **3.** *Ae. chaussieri* (this study, n = 5) | 8.1 (1.1) | 9.0 (1.1) | **0.5 (0.2)** |  |  |  |  |  |
| **4.** *Ae. simpsoni* (this study, main cluster, n = 10) | 10.9 (1.3) | 11.1 (1.2) | 9.9 (1.2) | **0.5 (0.2)** |  |  |  |  |
| **5.** *Ae. simpsoni* (this study, WSV366 and WSV451, n = 2) | 8.7 (1.2) | 8.9 (1.1) | 8.3 (1.1) | 3.9 (0.8) | **0.6 (0.3)** |  |  |  |
| **6.** *Ae. simpsoni* (GenBank, n = 3) | 8.0 (1.1) | 8.7 (1.1) | 7.7 (1.1) | 3.9 (0.8) | 1.2 (0.4) | **0.6 (0.3)** |  |  |
| **7.** *Ae. vittatus* (this study, n = 6) | 10.1 (1.2) | 10.7 (1.2) | 8.9 (1.2) | 9.2 (1.2) | 8.5 (1.2) | 8.3 (1.2) | **0.9 (0.3)** |  |
| **8.** *Ae. vittatus* (GenBank, n = 3) | 10.5 (1.3) | 10.9 (1.2) | 8.9 (1.2) | 9.5 (1.2) | 8.6 (1.2) | 8.5 (1.2) | 1.1 (0.3) | **0.6 (0.3)** |

Values are mean uncorrected p-distances (%) with bootstrap standard errors (1,000 replicates) in parentheses. Within-group distances are on the diagonal (bold); between-group distances are below the diagonal. Distances were calculated in MEGA 12 using pairwise deletion (573 positions; 44 sequences, outgroup excluded). *Aedes chaussieri* has no GenBank reference sequence.

*Aedes vittatus* from all three sites clustered with reference sequences from Kenya, Guinea and South Africa and differed from them by 1.1% (SE 0.3%). The 12 *Ae. metallicus* sequences from this study formed a well-supported cluster (99%) within the *Ae. metallicus* clade (97%) and differed from the GenBank reference sequences by 6.6% (SE 0.9%). The reference sequences were themselves divergent (5.7%, SE 0.8%), indicating substantial *cox1* variation within *Ae. metallicus* as represented in public databases. Eleven of the sequences were from Rabai and one from Tononoka. Also, several mosquitoes initially identified as *Ae. metallicus* by morphology were reassigned to *Ae. simpsoni* s.l. following molecular identification, highlighting the difficulty of separating these species morphologically.

Two *Ae. simpsoni s.l cox1* lineages were present. Sequences WSV366 and WSV451 from Rabai clustered with the reference sequences from South Africa, Cameroon and Kenya (1.2%, SE 0.4%). The remaining ten sequences, from Rabai, Tononoka and Ganjoni, formed a separate clade (100%) that differed by 3.9% (SE 0.8%) from both the references and WSV366 and WSV451.

The five *Ae. chaussieri* sequences, all from Rabai, formed a tight clade (99%; within-group distance 0.5%) and differed from all other groups by 7.7-11.1%. They were about equally distant from the *Ae. simpsoni* references (7.7%, SE 1.1%) and from our *Ae. metallicus* (8.1%, SE 1.1%). No *Ae. chaussieri* sequences were available in GenBank or the Barcode of Life Data System (BOLD) at the time of writing, and to our knowledge these are the first *cox1* sequences reported for this species.

### Arbovirus screening of field-collected mosquitoes

A total of 3,061 adult female *Ae. aegypti* (urban: 1,319 in 89 pools; rural: 1,742 in 111 pools) were screened for alphaviruses and flaviviruses specifically targeting dengue and chikungunya, which represent two endemic arboviruses in the coastal region of Kenya. All pools tested negative for both viral genera, while the positive controls amplified and the no-template controls remained negative, confirming the assay performed as expected. This gave a minimum infection rate (MIR) of 0 per 1,000 mosquitoes for each genus across all sites.

## Discussion

We demonstrate contrasting patterns in adult density and host blood-meal sources of *Ae. aegypti* populations across an urban, peri-urban, and rural interface in coastal Kenya, a region endemic for diverse arboviruses including dengue and chikungunya [23,35,36]. Although we did not detect dengue and chikungunya in any *Ae. aegypti* pool, the density and bionomics of this vector suggest a primary role in arbovirus transmission in the region. Molecular phylogeny confirmed the presence of peri-domestic and sylvatic vectors like *Ae. vittatus*, *Ae. simpsoni s.l, Ae. metallicus* and *Ae. chaussieri* along the interface, although at relatively lower numbers compared to *Ae. aegypti.* The observed differences in *Ae. aegypti* density, blood-feeding pattern, and the presence of potential secondary vectors indicate that urbanisation influences several ecological traits associated with arbovirus transmission risk.

*Aedes aegypti* densities were consistently higher in urban sites compared to the rural sites, a finding that is consistent with those reported in other studies [22,25,27]. Across the two sampling years, *Ae. aegypti* density in the urban and peri-urban sites remained relatively stable. This stability was likely because domestic water stored in artificial containers (a common practice in the region) continued to provide suitable and steady breeding habitats even under drier conditions, thereby buffering *Ae. aegypti* populations against interannual environmental variability [24]. In contrast, rainfall at the rural site was greatly reduced between the two years, falling from 4.8 to 0.2 mm/day, while the change was smaller in the urban and peri-urban sites (Table S1). *Ae. aegypti* density at Rabai fell along with this reduction in rainfall, and the site also had lower humidity and a wider daily temperature range in the drier year (Fig. 2). This suggests that rural populations, which rely on rain-filled outdoor breeding sites, are more affected by changes in rainfall. The observed interannual variation in *Ae. aegypti* densities between urban and rural sites could therefore have epidemiological significance in the emergence of arboviral diseases, with more outbreaks associated with the urban site, as is currently the case in the region [23,36]. A limitation of this study is that sampling targeted the long rainy season rather than the full year, limiting assessment of longitudinal vector density and dynamics [22]. Also, rainfall was compared between years but was not incorporated into formal statistical models. Thus, the mechanisms underlying the observed differences in mosquito density in this study remain inferential.

A more anthropophagic behaviour was observed for the urban *Ae. aegypti* population as opposed to the zoophilic tendency observed for the rural population. In the urban and peri-urban sites, 74-87% of blood meals were obtained from humans. Frequent feeding on humans increases human-mosquito contact and may enhance virus transmission efficiency in areas such as coastal Kenya, where diverse arboviruses actively circulate [12]. The high human blood-feeding observed in the urban *Ae. aegypti* populations in this study is consistent with the strongly anthropophilic behaviour reported for this vector in several arbovirus-endemic regions globally [22,34,47,48]. A combination of high vector density and human feeding, particularly in the urban and peri-urban sites, therefore corroborates reports of recurrent urban arbovirus outbreaks in Mombasa County, Kenya [23,35,36]. In contrast, a more opportunistic feeding behaviour was observed in the rural site, with only 40% human blood-feeding and a significant proportion of blood meals obtained from domestic animals, rodents, and reptiles. This broader host range indicates that *Ae. aegypti* could exploit available vertebrate hosts when opportunities for feeding on humans are reduced [13,29], facilitating arbovirus spillover across vertebrate species. This urban-rural difference in host use could reflect host availability or an intrinsic feeding preference [22]. Feeding preference in *Ae. aegypti* is associated with vector genetics, with the *Ae. aegypti aegypti* subspecies preferentially feeding on humans, whereas *Ae. aegypti formosus* is more of a generalist. Although these subspecies have been documented at our rural field site, subspecies assignment was based on differences in mosquito behavioural traits, since molecular identification tools remain limited [1,49].

In addition to *Ae. aegypti,* we collected peri-domestic and sylvatic vectors including *Ae. vittatus*, *Ae. simpsoni* s.l., *Ae. metallicus,* and *Ae. chaussieri*, although in low numbers. The low numbers may partly reflect bias in our sampling tool. BG-traps are widely used for *Ae. aegypti* collection, but may not be equally effective for sampling other *Aedes* species, especially *Ae. vittatus.* Much higher numbers of *Ae. vittatus* were reported in another study in Mombasa that used human landing collections and night-time BG-trap collections [30], suggesting that standard daytime BG-trap surveys may underestimate the abundance of this species. Based on this, the low abundance observed in our study could therefore reflect differences in daily activity rather than true rarity of this species. Likewise, higher numbers of *Ae. bromeliae*, a dominant member of the *Ae. simpsoni* complex, were previously recorded in human landing catches than in BG-traps [30]. Finally, while the abundance of *Ae. metallicus* and *Ae. chaussieri* in our adult collections was low, we lack sufficient information to assess how well BG-traps sample these species.

Among the peri-domestic and sylvatic vectors, only *Ae. simpsoni* s.l. populations remained stable between the years. *Aedes vittatus* became more abundant in 2024, the drier year, and *Ae. metallicus* and *Ae. chaussieri*, which were predominantly collected from the rural site, declined. This decline mirrored the pattern observed for *Ae. aegypti* at Rabai, indicating that rural *Aedes* species populations are also more affected by changes in rainfall. The stability of *Ae. simpsoni* s.l. suggests that this species could maintain a low-level but stable contribution to arbovirus transmission risk in the region. Overall, while these peri-domestic and sylvatic species may have been under-sampled, especially those with different activity patterns or host-seeking behaviour, the strong dominance of *Ae. aegypti* across both (peri-)urban and rural sites suggests that these species play a secondary role in arbovirus transmission in the region, although information on their bionomics is limited. While we did not collect any blood-fed peri-domestic or sylvatic species, previous work in Rabai suggests that members of the *Ae. simpsoni* complex readily feed on humans [50]. Several laboratory and field reports in the region implicate these vectors in arbovirus transmission [14,16], and their role in evolving arbovirus transmission dynamics in coastal Kenya and beyond warrants continued surveillance [7].

The molecular identity of these peri-domestic and sylvatic vectors was confirmed using *cox1* barcoding. Each species formed a well-supported clade and revealed genetic structure within and between clades that morphological identification alone would not have captured (Fig. 5). *Aedes vittatus* was genetically homogeneous across study sites, with very close similarity to GenBank reference sequences from West, Central and Southern Africa (1.1% divergence), indicating that both rural and urban populations belonged to the same lineage. Previous laboratory studies confirm that *Ae. vittatus* is a competent vector for chikungunya, yellow fever and Zika viruses in parts of Africa [13,15]. This, together with its presence across the study sites, justifies including it in *Aedes* surveillance programs. A single *Ae. simpsoni* s.l. lineage was detected in the urban sites and two in the rural site. The smaller lineage matched GenBank reference sequences from across Africa, while the larger lineage differed by 3.9%. The *Ae. simpsoni* complex comprises at least three members (*Ae. bromeliae*, *Ae. lilii* and *Ae. simpsoni s.s.*) that are difficult to distinguish morphologically. *Aedes bromeliae* is anthropophilic, a competent yellow fever virus vector [16], and the dominant member of this complex in coastal Kenya [50]. Our results reveal more than one *Ae. simpsoni cox1* lineage in coastal Kenya, and highlight the need for finer-scale molecular markers (ITS2) to confirm sibling-species identity and assess local arbovirus transmission risk. *Aedes metallicus* sequences differed from GenBank references by 6.6%. However, the references also differed from one another by 5.7%, pointing to poorly characterised diversity within this species in public databases rather than a locally distinct lineage. We also report the first *cox1* sequences for *Ae. chaussieri*, a *Stegomyia* species of the Poweri Group [37]. It was clearly distinct from all other species (7.7-11.1%), and these sequences provide a molecular reference for identifying it in future surveys. Together, these findings show that morphological identification alone may underestimate the diversity of *Aedes* vectors in coastal Kenya, and that molecular confirmation should accompany routine surveillance. These conclusions are based on a single mitochondrial marker, and confirmation with nuclear markers is needed.

All mosquito pools screened tested negative for dengue and chikungunya viruses. The absence of virus detection does not indicate the absence of virus circulation within the study area, especially given recurrent outbreak reports of these arboviruses in the region [23,35,36]. This result should be interpreted with caution because arbovirus infection rates in field-collected mosquitoes are generally low, particularly outside outbreak periods [51]. Detecting virus in field-collected mosquitoes is therefore an inefficient way to confirm local circulation, so this negative result is not unexpected. Nonetheless, the ecological patterns documented here provide information on climatic and ecological traits that maintain local arbovirus transmission, or that may influence transmission should viruses be introduced [52,53]. Higher adult density and increased human feeding would favour virus amplification and transmission in the urban sites in Mombasa compared with the rural site, Rabai.

### Conclusions

*Aedes aegypti* dominated across all study sites, with urban and peri-urban populations staying stable across the two years, likely because artificial water containers kept breeding sites available. On the contrary, rural populations declined in the drier year when rainfall dropped greatly. The high and stable urban densities together with mostly human feeding (74-87%) create conditions that could support transmission of dengue or chikungunya if these viruses circulate. Molecular barcoding confirmed four potential secondary arbovirus vectors, revealed more than one *Ae. simpsoni* s.l. *cox1* lineage in coastal Kenya and provided the first *cox1* sequences for *Ae. chaussieri*. These findings support integrating molecular identification into routine *Aedes* surveillance and the need to explore control approaches such as *Wolbachia*-based strategies for *Ae. aegypti* control [51,54,55].

### Ethical Approval

Approvals to conduct this study were obtained from the National Commission for Science, Technology and Innovation, Nairobi, Kenya (NACOSTI-Ref No: 734878) and the Department of Health Services, Mombasa County (Ref. MCG/COPH/RCH./120). Ethical approval was obtained from Amref Ethics and Scientific Review Committee (REF: AMREF-ESRC P1387/2023) and permission was sought from village chiefs and heads of household to include their communities and houses in the adult surveys.

### Consent for publication

Not applicable.

### Availability of data and materials

All data generated or analysed during this study are included in this published article and its supplementary information files.

## Authors Contribution

SBA conceived and designed the experiments. DOO, INK, and SBA conducted the experimental work. SBA analysed the data. SBA drafted the manuscript with subsequent contributions and revisions from GLH, EH and BT. All authors read and approved the final manuscript.

## Acknowledgement

We recognise the technical support of David Mbuvi and Peter Muasa (ICIPE) in mosquito collection and John Gachoya in mosquito identification. We are grateful to Komi Mensah Agboka at ICIPE for producing the map of the study area. We are also grateful for the support from the Ministry of Health team in Mvita and Changamwe subcounty (Mombasa County), the local chiefs, and community members of Ganjoni, Tononoka, Changamwe, and Rabai.

---

**Table S1.** Mean weather conditions recorded during the sampling period across the urban, peri-urban, and rural sites in coastal Kenya. The variables shown include mean temperature, diurnal temperature range (DTR), relative humidity, and mean daily rainfall for the 2023 and 2024 long rainy seasons.

| Site | Year | Mean temp (<sup>o</sup>C) | DTR (<sup>o</sup>C) | Relative humidity (%) | Rainfall (mm day<sup>-1</sup>) |
|---|---|---|---|---|---|
| Ganjoni (urban Island) | 2023 | 24.1 | 6.3 | 85.8 | 6.2 |
| Ganjoni (urban Island) | 2024 | 24.9 | 6.7 | 82.5 | 2.9 |
| Tononoka (urban Island) | 2023 | 24.3 | 6.3 | 86.0 | 5.4 |
| Tononoka (urban Island) | 2024 | 25.1 | 6.4 | 82.9 | 2.9 |
| Changamwe<br>(peri-urban mainland) | 2023 | 23.9 | 6.2 | 85.4 | 6.0 |
| Changamwe<br>(peri-urban mainland) | 2024 | 25.0 | 6.7 | 82.3 | 2.9 |
| Rabai (rural) | 2023 | 24.5 | 6.4 | 86.2 | 4.8 |
| Rabai (rural) | 2024 | 24.6 | 7.5 | 77.9 | 0.2 |

**Table S2.** *Aedes cox1* sequences generated in this study, showing isolate code, species, collection site and date, and GenBank accession number. Lineage denotes the two *Ae. simpsoni* s.l. clades recovered.

| **Isolate** | **Species** | **Lineage** | **Site** | **Collection date** | **GenBank accession** |
|---|---|---|---|---|---|
| WSV386 | *Aedes simpsoni s.l.* | II | Ganjoni (urban) | May-2024 | QB480916 |
| WSV555 | *Aedes simpsoni s.l.* | II | Rabai (rural) | Jun-2024 | QB480917 |
| WSV377 | *Aedes simpsoni s.l.* | II | Tononoka (urban) | May-2024 | QB480918 |
| WSV370 | *Aedes simpsoni s.l.* | II | Tononoka (urban) | May-2024 | QB480919 |
| WSV558 | *Aedes simpsoni s.l.* | II | Rabai (rural) | Jun-2024 | QB480920 |
| WSV357 | *Aedes simpsoni s.l.* | II | Rabai (rural) | Jun-2024 | QB480921 |
| WSV387 | *Aedes simpsoni s.l.* | II | Ganjoni (urban) | May-2024 | QB480922 |
| WSV35 | *Aedes simpsoni s.l.* | II | Ganjoni (urban) | Jun-2023 | QB480923 |
| WSV379 | *Aedes simpsoni s.l.* | II | Ganjoni (urban) | May-2024 | QB480924 |
| WSV463 | *Aedes simpsoni s.l.* | II | Rabai (rural) | Jun-2023 | QB480925 |
| WSV451 | *Aedes simpsoni s.l.* | I | Rabai (rural) | Jun-2023 | QB480926 |
| WSV366 | *Aedes simpsoni s.l.* | I | Rabai (rural) | Jun-2024 | QB480927 |
| WSV454 | *Aedes chaussieri* |  | Rabai (rural) | Jun-2023 | QB480928 |
| WSV552 | *Aedes chaussieri* |  | Rabai (rural) | Jun-2023 | QB480929 |
| WSV441 | *Aedes chaussieri* |  | Rabai (rural) | Jun-2023 | QB480930 |
| WSV1 | *Aedes chaussieri* |  | Rabai (rural) | Jun-2023 | QB480931 |
| WSV20 | *Aedes chaussieri* |  | Rabai (rural) | Jun-2023 | QB480932 |
| WSV437 | *Aedes metallicus* |  | Rabai (rural) | Jun-2023 | QB480933 |
| WSV498 | *Aedes metallicus* |  | Tononoka (urban) | Jun-2023 | QB480934 |
| WSV439 | *Aedes metallicus* |  | Rabai (rural) | Jun-2023 | QB480935 |
| WSV17 | *Aedes metallicus* |  | Rabai (rural) | Jun-2023 | QB480936 |
| WSV2 | *Aedes metallicus* |  | Rabai (rural) | Jun-2023 | QB480937 |
| WSV10 | *Aedes metallicus* |  | Rabai (rural) | Jun-2023 | QB480938 |
| WSV435 | *Aedes metallicus* |  | Rabai (rural) | Jun-2023 | QB480939 |
| WSV449 | *Aedes metallicus* |  | Rabai (rural) | Jun-2023 | QB480940 |
| WSV453 | *Aedes metallicus* |  | Rabai (rural) | Jun-2023 | QB480941 |
| WSV436 | *Aedes metallicus* |  | Rabai (rural) | Jun-2023 | QB480942 |
| WSV434 | *Aedes metallicus* |  | Rabai (rural) | Jun-2023 | QB480943 |
| WSV447 | *Aedes metallicus* |  | Rabai (rural) | Jun-2023 | QB480944 |
| WSV9 | *Aedes vittatus* |  | Rabai (rural) | Jun-2023 | QB480945 |
| WSV3 | *Aedes vittatus* |  | Rabai (rural) | Jun-2023 | QB480946 |
| WSV402 | *Aedes vittatus* |  | Tononoka (urban) | Jun-2023 | QB480947 |
| WSV40 | *Aedes vittatus* |  | Ganjoni (urban) | Jun-2023 | QB480948 |
| WSV22 | *Aedes vittatus* |  | Ganjoni (urban) | Jun-2023 | QB480949 |
| WSV404 | *Aedes vittatus* |  | Tononoka (urban) | Jun-2023 | QB480950 |

